# Metabolic memory and mitochondrial function shape stress adaptation in budding yeast adenine auxotrophs

**DOI:** 10.64898/2026.12.03.771149

**Authors:** Z. Ozoliņa, A. Zīle, K. Mehaņikova, K. Pleiko, J. Liepiņš

## Abstract

Purine starvation induces a stress-resistant state in budding yeast, but the contribution of mitochondrial metabolism to this response and subsequent growth recovery remains unclear. We examined *Saccharomyces cerevisiae* mutants disrupted at different steps of *de novo* purine biosynthesis after adenine, nitrogen or carbon starvation. To assess the contribution of respiration, we compared parental strains, antimycin A-treated cells and respiration-deficient petite derivatives. The *ade4*Δ, *ade8*Δ and *ade2*Δ mutants retained measurable oxygen consumption, whereas *ade16*Δ*ade17*Δ showed no detectable oxygen consumption and exhibited a petite-like growth phenotype. Following nitrogen starvation, antimycin A-treated cells generally survived oxidative and thermal stress better than the corresponding petite strains. After purine starvation, however, petite strains retained substantial resistance to these stresses, while desiccation survival remained low. Purine starvation also shortened the lag phase of several respiration-deficient strains during subsequent growth under hydrogen peroxide stress. However, no consistent advantage was observed during adaptation to galactose or growth in the presence of metabolic inhibitors. These findings indicate that purine starvation can promote stress survival and growth recovery despite impaired respiration, but that its effects depend on the subsequent challenge.

## Introduction

Purines are essential in all eukaryotic cells and participate in energy transfer, nucleic acid synthesis, signalling, and cofactor metabolism. *De novo* purine biosynthesis occurs in the cytosol and is an energetically demanding process, requiring ATP and several metabolites derived from central carbon and amino acid metabolism [1]. Its requirements for amino acids and folate-derived one-carbon units also connect the pathway to central carbon, amino acid, and one-carbon metabolism [2]. In *Saccharomyces cerevisiae*, purine biosynthesis is also connected to mitochondrial metabolism through the supply of one-carbon units [3, 4]. Mammalian cells show a more direct spatial association, where *de novo* adenine biosynthesis enzymes assemble into mitochondria-associated purinosomes [5]. Although purinosomes have not been demonstrated in yeast, several yeast purine-metabolism enzymes can also reorganise into intracellular structures under specific metabolic conditions [6, 7, 8]. Disruption of *de novo* purine synthesis may therefore have consequences beyond nucleotide deficiency, affecting one-carbon metabolism, energy-dependent processes, and mitochondrial physiology. The *de novo* adenine biosynthesis pathway is highly conserved across prokaryotes and eukaryotes, with the same core sequence of reactions from PRPP to IMP; the main differences concern enzyme organisation, including the fusion of several catalytic activities in animals [9, 10]. The functional similarity of purine metabolism between yeast and humans makes budding yeast a useful model for studying these relationships [9, 11].

Our previous analysis of *de novo* adenine-pathway deletion mutants pointed to transcriptional changes involving mitochondrial and respiratory functions [12]. However, transcriptomic data alone could not establish whether respiratory activity was altered or whether mitochondrial function contributed to the increased stress resistance induced by purine starvation. Mitochondria can influence stress survival through several, yet sometimes opposing, mechanisms. In addition to ATP production, they contribute to redox homeostasis and multiple biosynthetic processes, while the respiratory chain itself is also a source of reactive oxygen species. Severe mitochondrial impairment can reduce stress resistance: yeast cells lacking mitochondrial DNA or carrying respiratory-chain defects can be hypersensitive to oxidative stress, and functional mitochondria contribute to survival during desiccation and rehydration [13, 14, 15]. However, respiration is not universally required for survival during starvation. Across several nutrient-starvation conditions, survival correlates more strongly with oxidative-stress defence and non-respiratory mitochondrial functions than with respiration itself [16]. Loss of the electrochemical gradient across the mitochondrial membrane induces compensatory nuclear responses, including RTG-dependent retrograde signalling and broader transcriptional remodelling [17, 18]. Thus, mitochondrial dysfunction may reduce stress resistance by limiting respiratory capacity while simultaneously promoting alternative adaptive responses.

Cellular adaptation also depends on the metabolic state established before an environmental transition. This form of metabolic memory is particularly evident during shifts between carbon sources. When budding yeast is transferred from glucose to galactose or other alternative carbon sources, the duration of the lag phase depends strongly on preceding growth conditions, and establishment of respiratory metabolism represents an important rate-limiting step [19, 20]. Nutrient-signalling pathways, including PKA, TORC1, Snf1, and Pho85, integrate environmental signals and shape entry into quiescence [21]. Recent work further showed that respiration during the early phase of glucose withdrawal is required to initiate a quiescence-specific adaptive programme, whereas prior activation of the Msn2/4-dependent environmental stress response can preserve survival in respiration-deficient cells [22]. Respiratory competence and nutrient history are therefore closely connected, raising the question of whether purine starvation also affects subsequent growth recovery and adaptation to alternative carbon sources.

In this study, we examined how the position of the metabolic block in *de novo* purine biosynthesis and the preceding nutrient conditions affect respiratory activity and subsequent stress responses in *S. cerevisiae*. We also investigated whether purine-starvation-induced stress resistance is preserved when respiration is impaired, by comparing parental strains, antimycin A-treated cells and respiration-deficient petite derivatives. Cells cultured in SD+, N- and ade- media were compared using oxygen consumption measurements and stress tolerance assays; furthermore, by including cells cultured in C- medium, adaptation experiments were also carried out for growth on galactose and under chronic stress conditions. This approach provided a framework for understanding how purine availability, mitochondrial function, and nutrient history interact to shape cellular stress adaptation and metabolic flexibility. More broadly, these relationships may be relevant to eukaryotic systems with altered purine metabolism.

## Methods

### Yeast strains

*Saccharomyces cerevisiae* strains used in this study were derived from the CEN.PK113-7D background (Table 1). Stock cultures were maintained at −80 °C in 15% glycerol containing 0.9% NaCl and recovered on YPD 2% agar at 30 °C before use. Working cultures were maintained on YPD agar at 4 °C and periodically re-streaked onto fresh plates.

**Table 1.** *Saccharomyces cerevisiae* strains used in this study.

| **Strain** | **Genotype** | **LU MBI collection no.** | **Origin** |
|---|---|---|---|
| CEN.PK prototroph | CEN.PK113-7D MATa | Y78 | Gift from Peter Richard, VTT Biotechnology, Finland |
| *ade2Δ* | CEN.PK113-7D MATa ade2::KanMX | Y211 | LU MBI collection |
| *ade4Δ* | CEN.PK113-7D MATa ade4::KanMX | Y249 | LU MBI collection |
| *ade8Δ* | CEN.PK113-7D MATa ade8::KanMX | Y218 | LU MBI collection |
| *ade16Δade17Δ* | CEN.PK113-7D MATa ade16::KanMX ade17::KanMX | Y257 | LU MBI collection |
| CEN.PK prototroph ρetite | CEN.PK113-7D MATa petite | Y288 | This study |
| *ade2Δ* ρetite | CEN.PK113-7D MATa ade2::KanMX petite | Y284 | This study |
| *ade4Δ* ρetite | CEN.PK113-7D MATa ade4::KanMX petite | Y282 | This study |
| *ade8Δ* ρetite | CEN.PK113-7D MATa ade8::KanMX petite | Y285 | This study |

Respiratory-deficient petite derivatives were generated by treating cells with 10 µg/mL ethidium bromide for 1 h. The ρetite phenotype was verified by the absence of growth on non-fermentable carbon sources (citrate and acetate) and by 2,3,5-triphenyltetrazolium chloride staining. Respiratory-competent colonies developed a red colour, whereas petite colonies remained unstained [23].

### Media and cultivation conditions

A synthetic defined medium was prepared according to Miller et al. [24] with 2% glucose. Glucose was autoclaved separately as a 20% (w/v) stock solution and added aseptically after sterilisation. Unless stated otherwise, media and solutions were autoclaved at 121 °C for 15 min. Synthetic defined medium (SD+) additionally contained 100 mg L⁻¹ adenine hemisulfate. Nitrogen-starvation medium (N−) lacked ammonium sulfate, carbon-starvation medium (C−) lacked glucose, and adenine-starvation medium (ade−) lacked adenine hemisulfate. All other components were maintained at the same concentrations as in SD+. Adenine hemisulfate and ammonium sulfate were added from separately prepared stock solutions. Because the *ade16*Δ*ade17*Δ strain was also auxotrophic for histidine, its media were supplemented with 100 mg L⁻¹ histidine unless stated otherwise.

Cell cultures were incubated at 30 °C with orbital shaking at 180 rpm, volumes did not exceed one-fifth of the nominal flask volume. Cell density was monitored by measuring optical density at 600 nm (OD₆₀₀) using a HALO VIS-20 spectrophotometer (Dynamica Scientific, UK). Growth kinetics were recorded using an Infinite M200 PRO multimode plate reader (Tecan, Switzerland), and 384-well plates were prepared using an OT-2 liquid-handling robot (Opentrons, USA).

### Preparation of cells and nutrient starvation

Experiments were initiated from single colonies inoculated into 5 mL SD+ and cultivated for 16–20 h at 30°C and 180 rpm. Overnight cultures were diluted into fresh SD+ and cultivated until they reached exponential phase at an OD₆₀₀ of approximately 1 (1*10^7^ cells/mL).

To establish nutrient starvation, exponentially growing cells were harvested by centrifugation at 6000 × g for 4 min, washed twice with sterile distilled water to remove residual nutrients, and resuspended in SD+, N−, C− or ade− medium at an initial OD₆₀₀ of approximately 1. Cultures were incubated for 4 h, so the respective nutrient-starvation state could be established.

### Oxygen consumption assay

pO_2_ electrodes (VISIFERM, Hamilton, USA) were calibrated using distilled water to correspond to 100% oxygen saturation at 30℃. Cell suspensions were aliquoted into three 3 mL aliquots at OD_600_=1, shaken for 10 seconds, and electrodes were immersed in the aliquots. Changes in pO_2_ were observed for 10 minutes and expressed graphically as the difference between the 5^th^ and the 10^th^ minute of measurement. For each strain and condition, three biological replicates were measured.

### Acute stress-tolerance assays

Acute stress-tolerance assays were performed as previously described [12], with minor modifications. Parental strains were preconditioned for 4 h in SD+, N- or ade- medium containing 50 µM antimycin A, while their corresponding petite derivatives were preconditioned in the same media without antimycin A. All cells after cultivation were harvested by centrifugation at 6000 × *g* for 4 min, washed twice with sterile distilled water, and resuspended in sterile distilled water to an OD₆₀₀ of 2. For each independent culture, three 1-mL aliquots were prepared per treatment.

For heat-stress treatment, cell suspensions were incubated at 50°C for 7 min. For oxidative-stress treatment, H₂O₂ was added to a final concentration of 10 mM, and cells were incubated for 20 min at room temperature. Cells were subsequently harvested by centrifugation and washed twice with sterile distilled water to remove residual H₂O₂. For desiccation treatment, cells were sedimented by centrifugation, the supernatant was removed completely, and the pellets were dried in a desiccator at 30 °C for 6 h in open centrifugation tubes. The dried pellets were rehydrated in 1 mL of sterile distilled water and thoroughly resuspended.

Following treatment, cell suspensions were serially diluted in sterile distilled water, and 5 µL of each dilution was spotted onto YPD agar. Plates were incubated at 30 °C for 24-48 h, after which colonies were counted and viable-cell concentrations were calculated as colony-forming units per millilitre (CFU mL⁻¹). To account for differences in cell recovery during washing and handling, the OD₆₀₀ of each suspension was measured immediately before serial dilution, and CFU mL⁻¹ values were normalised to the corresponding OD₆₀₀. Experiments were performed with three independent biological replicates, and at least eight technical replicates were spotted on YPD per treatment.

### Microplate growth assays

After 4 h of preconditioning, cells were harvested by centrifugation at 6000 × g for 4 min, washed twice with sterile distilled water, and resuspended in SD+ at an OD₆₀₀ of 0.4. Growth assays were performed in flat-bottom 384-well plates with a final volume of 80 µL per well and an initial OD₆₀₀ of 0.1 (1*10^6^ cells/mL). Plates for growth with metabolic inhibitors and for chronic oxidative stress were prepared using an OT-2 liquid-handling robot (Opentrons, USA) and incubated at 29.5 °C in an Infinite M200 PRO multimode plate reader. For growth with 2% glucose or 2% galactose in SD+ media with adenine, 96-well flat-bottom plates with a working volume of 200 µL were used, but all the other parameters were the same.

Before each OD₆₀₀ measurement, plates were shaken orbitally for 480 s and linearly for 120 s, both with an amplitude of 6 mm, followed by a 3-s settling period. Absorbance was measured at 600 nm with a bandwidth of 9 nm. Five consecutive readings were collected from each well at every time point and averaged. The plates were sealed with Parafilm to minimise evaporation during cultivation. Cell-free wells containing the corresponding medium and inhibitor or stressor were used to correct for background.

### Growth in the presence of metabolic inhibitors

After 4 h of preconditioning in SD+, N−, C−, or ade− medium, cells were washed and transferred to fresh SD+ containing metformin, methotrexate, sodium valproate, antimycin A, or no inhibitor as a control. The final inhibitor concentrations were 3.5 mM metformin, 4 mM methotrexate, 4 mM sodium valproate, and 50 µM antimycin A. Growth was monitored for 48 h under the microplate conditions described above. Each experiment included at least three independent biological replicates.

### Growth under oxidative stress

To assess growth during continuous exposure to oxidative or metal-induced stress, cells were preconditioned for 4 h as described above, washed, and transferred to SD+ containing H₂O₂, tert-butyl hydroperoxide (t-BuOOH), Cd(NO₃)₂, or no added stressor as a control. Final concentrations were 0.25 mM H₂O₂, 0.125 mM t-BuOOH, and 50 µM Cd(NO₃)₂. Growth was monitored for at least 40 h in the 384-well microplate as described above. Each experiment included at least four independent biological replicates.

### Transcriptomics

Data have been collected previously as described in Ozoliņa et al. [12]. Raw data were stored in the ENA database in PRJEB83589 (SD+), PRJEB83591 (N-) and PRJEB83590 (ade-). Three biological replicates were prepared for sequencing for each strain and medium condition; gene expression data were reanalysed in this study. Gene Ontology analyses were performed using RStudio 2026.08.2+200. The study was performed for genes with an adjusted p-value < 0.05 and a logFC difference of at least 1.5. GO term analysis was performed using the enrichGO function from the clusterProfiler package v4.20.0 [25, 26, 27, 28]. The *S. cerevisiae* genome annotation package org.Sc.sgd.db v3.22.0 was used [29]. GO enrichment analysis was performed for all ontologies using the Benjamini-Hochberg method for p-value adjustment. P- and Q-value cut-offs were set to 0.05 and 0.2, respectively. Only those GO terms with a fold enrichment change of at least |log₂FC| ≥ 1.5 were displayed.

### Data analysis and statistics

All data in this study were analysed using RStudio 2026.08.2+200 unless stated otherwise. Packages dplyr v1.2.1 and tidyr v1.3.2 were used for data handling, and ggplot2 v4.0.3, ggpubr v1.0.0, and patchwork v1.3.2 for visualisation. Welch t-test with Bonferroni multiple comparisons were performed using packages stats v4.6.1 and rstatix v1.1.0. Two-way ANOVA and PCA were performed with package stats v4.6.1, but PERMANOVA was performed with package vegan v2.7-5 and pairwise MANOVA with RVAideMemoire v0.9-83-12. Differences were considered statistically significant when p<0.05.

To calculate the growth curve descriptors, the media blank was subtracted from the growth curves. The maximum optical density was measured as the maximum OD detected at 600nm. Lag duration was calculated as the x-axis intercept of the slope of the log phase, where at least 7 time points form a straight line. The maximum specific growth rate (μ, h^-1^) was calculated as the maximum value of the slope, when Δt is 2.5 hours. The galactose/glucose ratio was calculated by dividing the lag in galactose by the lag in glucose.

For experiments with growth under chronic stress, PCA analyses were performed for each stress condition separately. Ellipses show 95% confidence regions for each strain. The effects of strain and preconditioning were evaluated using PERMANOVA on Euclidean distances from the standardised data. Pairwise differences between strains were assessed by pairwise MANOVA with 9999 permutations and Holm correction.

### Statement on AI-assisted language editing

During manuscript preparation, the authors used ChatGPT (OpenAI, GPT-6.2) for language editing, improvement of text structure, readability and style of author-written text. All suggestions were critically evaluated by the authors, who take full responsibility for the scientific content, interpretation and final version of the manuscript. The tool was not used to generate original research data, perform analyses, create figures, interpret results independently, or produce references. All scientific content, interpretations, and final wording were reviewed and approved by the authors, who take full responsibility for the manuscript.

## Results

Our previous study showed that purine starvation induces distinct physiological and transcriptional responses depending on the position of the disrupted step in *de novo* purine biosynthesis [12]. To examine whether these differences are accompanied by altered respiratory activity, we compared growth recovery, oxygen consumption and stress responses of the prototrophic CEN.PK strain and four adenine-biosynthesis mutants (*ade4*Δ, *ade8*Δ, *ade2*Δ and *ade16*Δ*ade17*Δ) following different nutrient-preconditioning treatments.

### Growth adaptation following nutrient starvation

To test whether purine starvation affects subsequent adaptation to a different carbon source, we compared growth after 4 h of cultivation in SD+, N-, C- or ade- medium, followed by transfer to SD+ containing either glucose or galactose (Figure 1; Supplementary Figure S2). The mean galactose-to-glucose lag ratios were above one for all strains and preconditioning conditions, as expected, indicating slower growth resumption in galactose. For the prototroph and the *ade4*Δ, *ade8*Δ and *ade2*Δ mutants, the ratios remained mostly between 1.4 and 2.1. Carbon starvation shortened the subsequent lag phase in both glucose and galactose across all tested strains, whereas purine starvation generally produced smaller changes, particularly shortening the lag phase in galactose in *ade2*Δ. The most distinct response was observed in *ade16*Δ*ade17*Δ, where carbon starvation reduced the galactose-to-glucose lag ratio to approximately 1.2, whereas nitrogen and purine starvation did not produce a comparable response. Overall, purine starvation did not provide a consistent advantage over other starvation conditions during subsequent adaptation to galactose.

**Figure 1.**
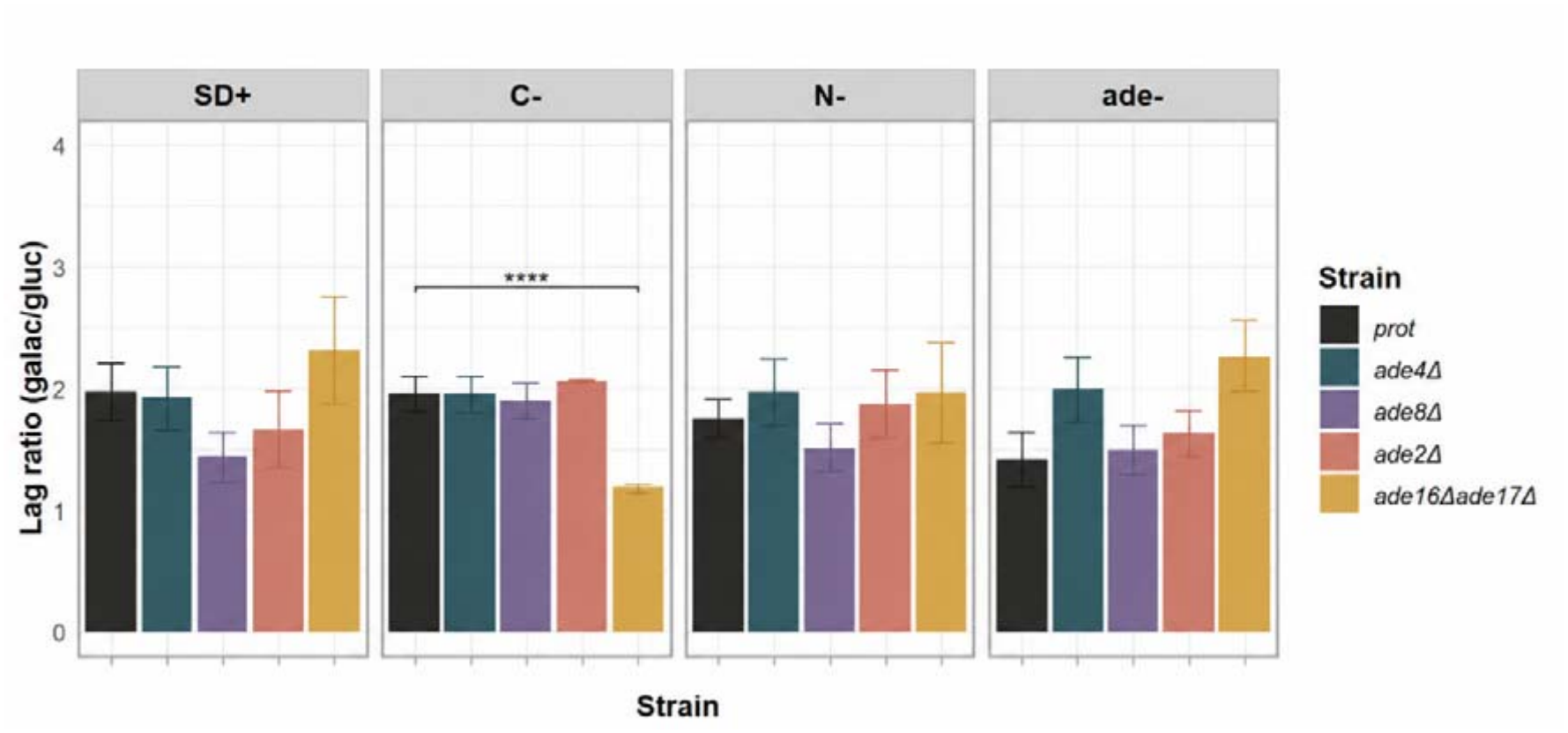
Galactose-to-glucose lag-phase ratios of adenine-biosynthesis mutants following 4 h of preconditioning in SD+, C−, N− or ade− medium. Bars represent the mean values calculated from at least three independent biological replicates, and error bars indicate standard deviations. Asterisks indicate statistically significant differences from the prototrophic strain within the same preconditioning condition (Welch’s t-test with Bonferroni correction; **** p < 0.0001).

We next examined whether nutrient starvation affects subsequent growth in the presence of metabolic inhibitors targeting respiration and related metabolic processes. Growth responses were represented as a phenotypic space defined by lag-phase duration and maximum optical density (ODmax) (Figure 2), with the corresponding specific growth rates (μ) presented in Supplementary Figure S3. In the absence of inhibitors, strain significantly affected all three parameters (two-way ANOVA, all p < 0.001), whereas preconditioning affected only lag duration (p = 0.023). No significant strain-by-preconditioning interactions were detected (Supplementary Tables S5–S7). Across the tested conditions, methotrexate and sodium valproate generally caused the strongest reductions in specific growth rates, whereas metformin had comparatively modest effects.

**Figure 2.**
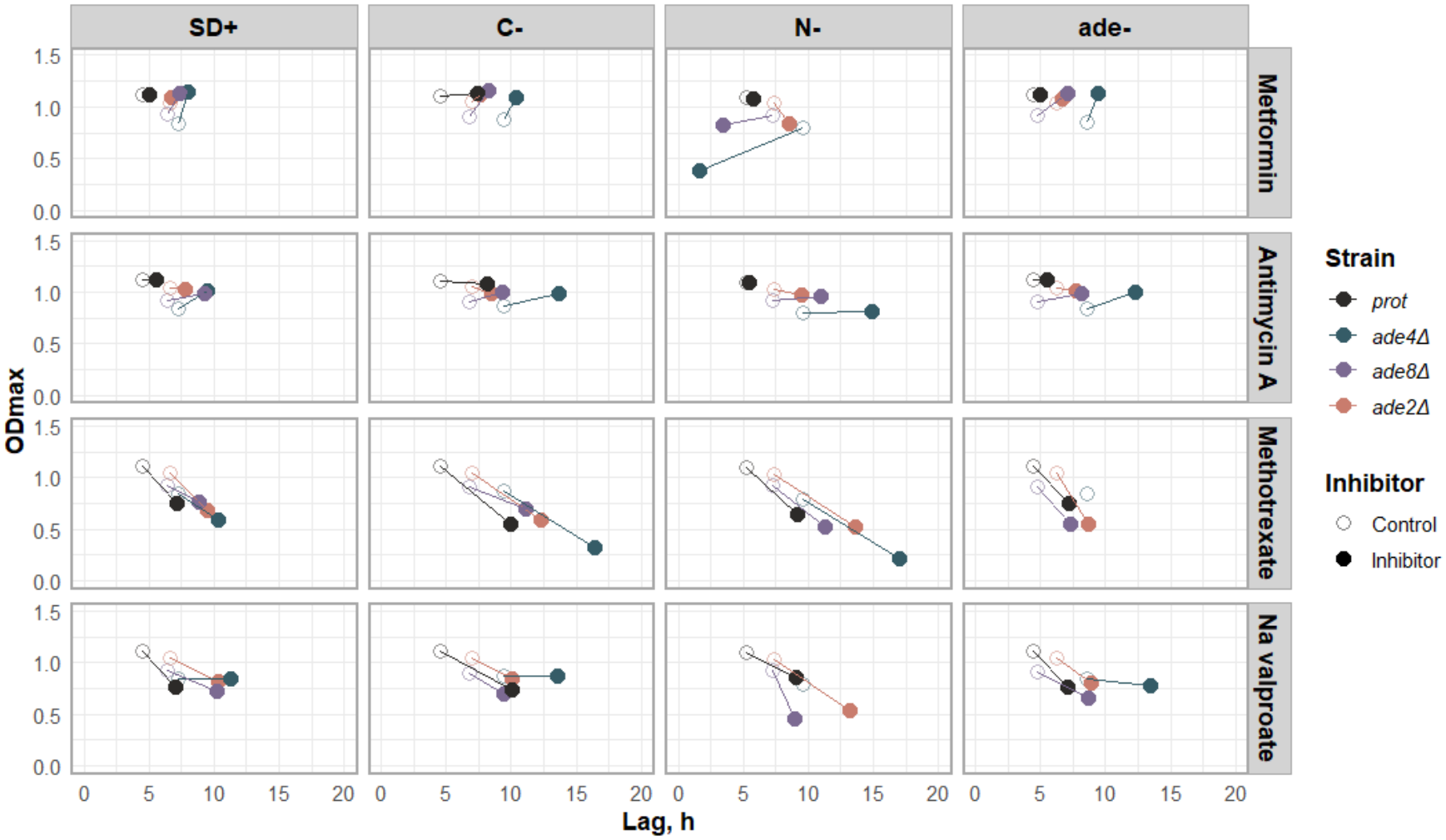
Phenotypic space of adenine-biosynthesis mutants exposed to metabolic inhibitors after different nutrient-preconditioning conditions. Phenotypic space was defined as ODmax (y-axis) and duration of Lag (x-axis). Colours denote the strains, while hollow dots indicate the controls and full dots indicate the presence of inhibitors, but lines connect each inhibitor-treated condition with its corresponding untreated control.

Metformin has been shown to extend chronological lifespan in *S. cerevisiae* and induce transcriptional changes associated with glucose uptake, mitochondrial maintenance and reduced protein translation [30]. Metformin generally produced modest changes in lag duration and ODmax (Figure 2). Following nitrogen starvation, however, the *ade4*Δ and *ade8*Δ mutants showed shorter lag phases accompanied by reduced ODmax, particularly in *ade4*Δ. Significant strain-by-preconditioning interactions were detected for all three growth parameters (Supplementary Tables S5–S7). Antimycin A directly blocks mitochondrial complex III, blocking electron transport and potentially increasing reactive oxygen species (ROS) production, while retrograde signalling reprograms carbon metabolism, cell cycle progression, and stress response pathways [31]. Antimycin A predominantly prolonged the lag phase, particularly in *ade4*Δ following starvation, whereas ODmax generally remained close to or exceeded that of the corresponding controls (Figure 2). Both lag duration and μ were significantly affected by strain, but not by preconditioning or their interaction. In contrast, ODmax was significantly affected by strain, preconditioning and their interaction (Supplementary Tables S5–S7).

Methotrexate generally produced pronounced growth inhibition, increasing lag duration and reducing both ODmax and specific growth rate (Figure 2; Supplementary Figure S3). It inhibits dihydrofolate reductase (DHFR), restricting the regeneration of tetrahydrofolate required for nucleotide and amino acid metabolism, including *de novo* purine biosynthesis [32]. In our experiments, the most pronounced changes were observed in *ade4*Δ following carbon or nitrogen starvation, whereas prior purine starvation was associated with a less pronounced response. Both strain and preconditioning significantly affected all three growth parameters, while their interaction was significant for ODmax and μ but not for lag duration (Supplementary Tables S5–S7). Sodium valproate also prolonged lag duration and reduced ODmax, although its effects were more heterogeneous than those of methotrexate. Sodium valproate affects inositol and phospholipid metabolism, MAP kinase signalling and cell-cycle progression [33], and impairs mitochondrial bioenergetics by reducing oxygen consumption [34]. The most pronounced growth inhibition was observed in nitrogen-starved *ade4*Δ, with a growth rate of approximately 0.03 h⁻¹ (Figure 2; Supplementary Figure S3). Significant strain-by-preconditioning interactions were detected for ODmax and μ, but not for lag duration (Supplementary Tables S5–S7). Taken together, the inhibitor experiments did not reveal a consistent protective effect of prior purine starvation, although some mutants showed less pronounced growth inhibition under particular conditions.

### Purine-biosynthesis mutants differ in mitochondrial gene expression and respiratory activity

To investigate whether the observed differences in growth responses were accompanied by changes in mitochondrial metabolism, we re-examined transcriptomic data from our previous study [12], focusing on genes associated with mitochondrial and respiratory functions (Figure 3). Following nitrogen starvation, upregulated genes in the prototroph and the *ade4*Δ, *ade8*Δ and *ade2*Δ mutants were enriched for aerobic respiration. In contrast, downregulated genes in *ade16*Δ*ade17*Δ were enriched for several mitochondrial processes, including respiratory-chain assembly, mitochondrial translation and protein import (Figure 3A). The cellular-component analysis revealed a similar pattern, with enrichment of downregulated genes associated with mitochondrial structures and protein-containing complexes (Figure 3B).

**Figure 3.**
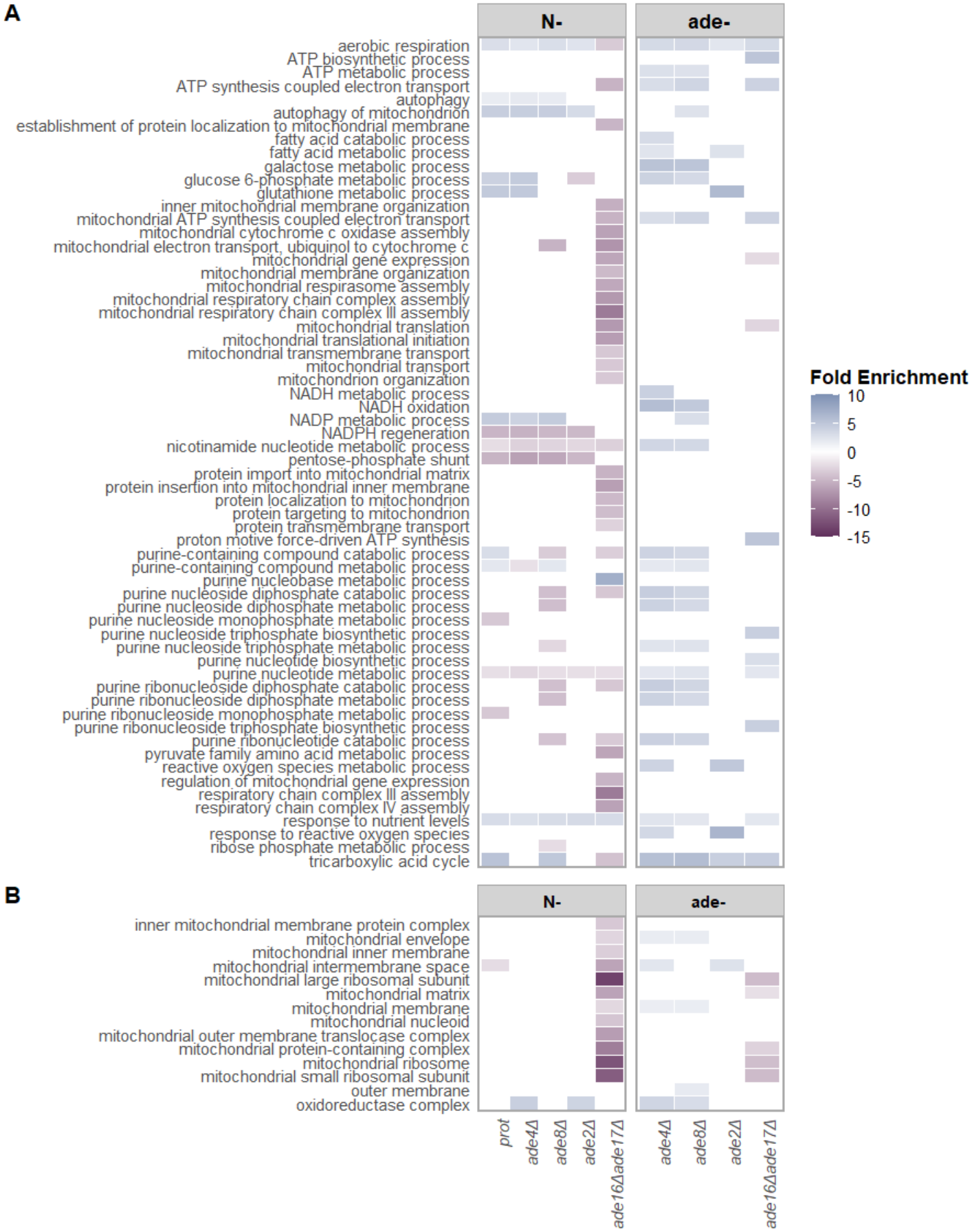
Gene Ontology enrichment of adenine biosynthesis pathway mutants, strains cultivated for four hours in SD+, N- and ade-, data normalized and fold change calculated against SD+; only terms with |logFC|≥ 1.5 and p.adjust <0.05 are shown. White tiles indicate GO terms for which no significant enrichment meeting the specified thresholds was detected. Colours show the fold enrichment. Data are arranged in two thematic blocks: A) Biological processes associated with energy and mitochondrial metabolism; B) Cellular components related to mitochondria.

Purine starvation produced a transcriptional response distinct from that observed after nitrogen starvation. In *ade4*Δ and *ade8*Δ, upregulated genes were enriched for processes associated with energy metabolism, electron transport, purine metabolism and the tricarboxylic acid cycle, as well as mitochondrial membrane components and oxidoreductase complexes (Figure 3). The response of *ade2*Δ was more restricted, although it included processes associated with reactive oxygen species metabolism and the tricarboxylic acid cycle. In *ade16*Δ*ade17*Δ, upregulated genes were enriched for ATP synthesis, purine metabolism and the tricarboxylic acid cycle, whereas downregulated genes were enriched for mitochondrial gene expression, translation and related mitochondrial structures. Thus, unlike the broad downregulation of mitochondrial processes observed following nitrogen starvation, purine starvation produced a mixed transcriptional response in this mutant.

To test whether transcriptional changes associated with mitochondrial processes were accompanied by altered respiratory activity, we measured oxygen consumption after 4 h of cultivation in SD+, N− or ade− medium (Figure 4). Petite derivatives of the prototroph and the *ade4*Δ, *ade8*Δ and *ade2*Δ mutants were included as respiration-deficient controls. These derivatives showed limited growth in SD+ medium, which was restored to varying degrees by supplementation or cultivation in rich medium (Supplementary Figure S1). Oxygen consumption, measured as the rate of oxygen depletion (ΔpO₂ min⁻¹), differed between strains and preconditioning conditions (Figure 4). In SD+, oxygen consumption was significantly higher in *ade4*Δ and *ade8*Δ than in the prototroph, whereas *ade2*Δ showed a smaller increase. Following nitrogen starvation, oxygen consumption was highest in the prototroph, although the differences between the prototroph and the adenine-biosynthesis mutants were not statistically significant. After purine starvation, all three mutants retained measurable oxygen consumption, with *ade4*Δ again showing a significantly higher rate than the prototroph. In contrast, oxygen consumption remained undetectable in *ade16*Δ*ade17*Δ under all three conditions, resembling the respiratory phenotype of the petite derivatives despite its distinct transcriptional responses to nitrogen and purine starvation.

**Figure 4.**
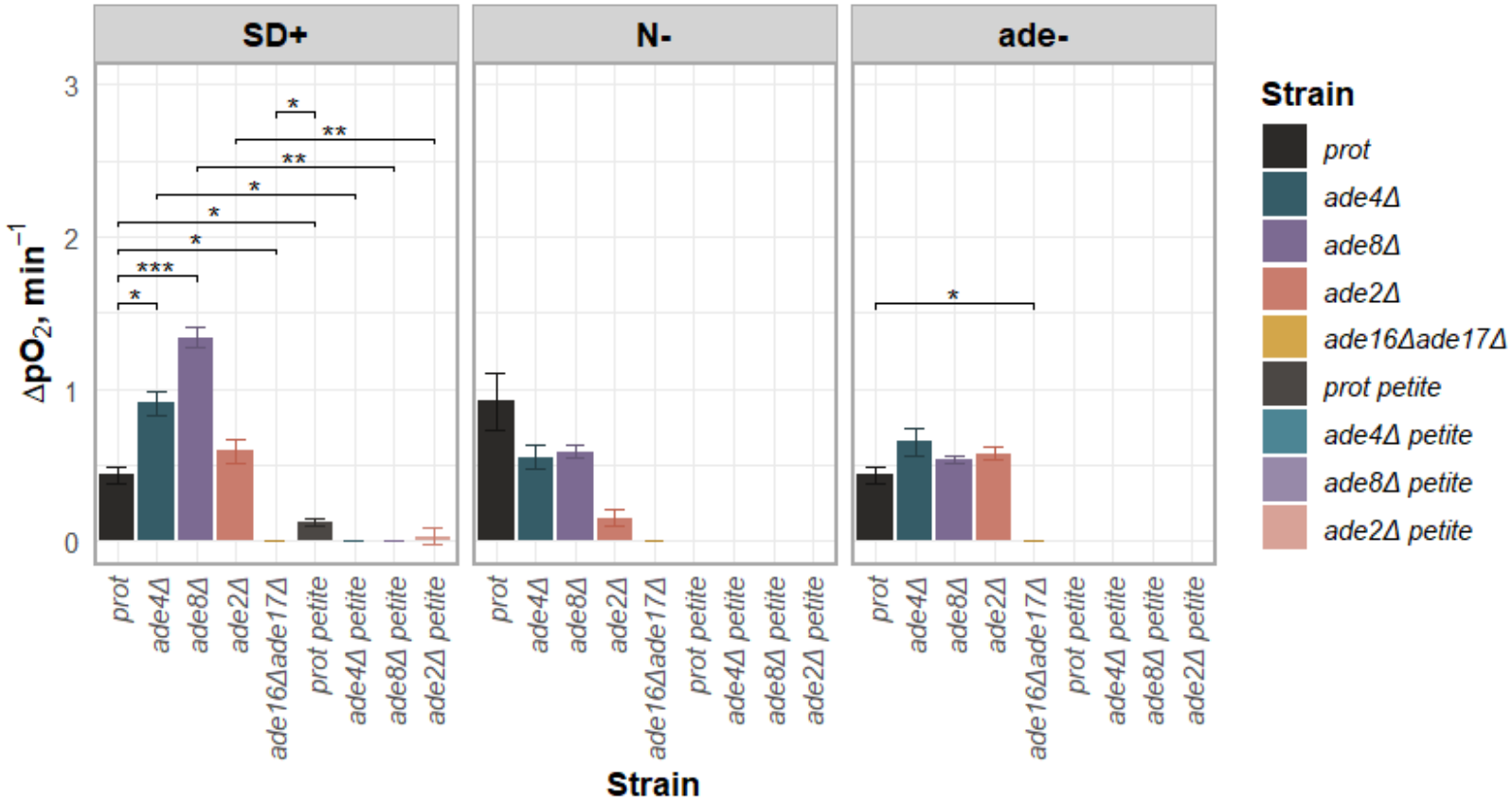
Oxygen consumption (ΔpO_2,_ min^-1^) of adenine biosynthesis mutants and their respective petite strains after 4 h of cultivation in SD+, N-, or ade- media; bars represent means ± SD from three independent biological replicates. The error bars denote the standard deviation. Asterisks denote statistically significant differences from prototroph (*prot*), prototroph petite (*prot petite*) and the mutant’s petite in the respective condition (Welch’s t-test, p<0.05).

### Purine starvation promotes stress resistance despite respiratory deficiency

Finally, we examined whether the stress resistance induced by purine starvation was preserved when mitochondrial respiration was impaired, and whether inhibition of the respiratory chain produced stress responses similar to those of respiration-deficient petite strains. We compared the survival of antimycin A-treated parental strains and their corresponding petite derivatives following preconditioning in SD+, N- or ade- medium and subsequent exposure to desiccation, oxidative or thermal stress (Figure 5). We also examined how respiratory state and preceding nutrient conditions affected growth under chronic oxidative and metal-induced stress by cultivating parental and petite strains in the presence of tert-butyl hydroperoxide, hydrogen peroxide or cadmium nitrate (Figure 6).

**Figure 5.**
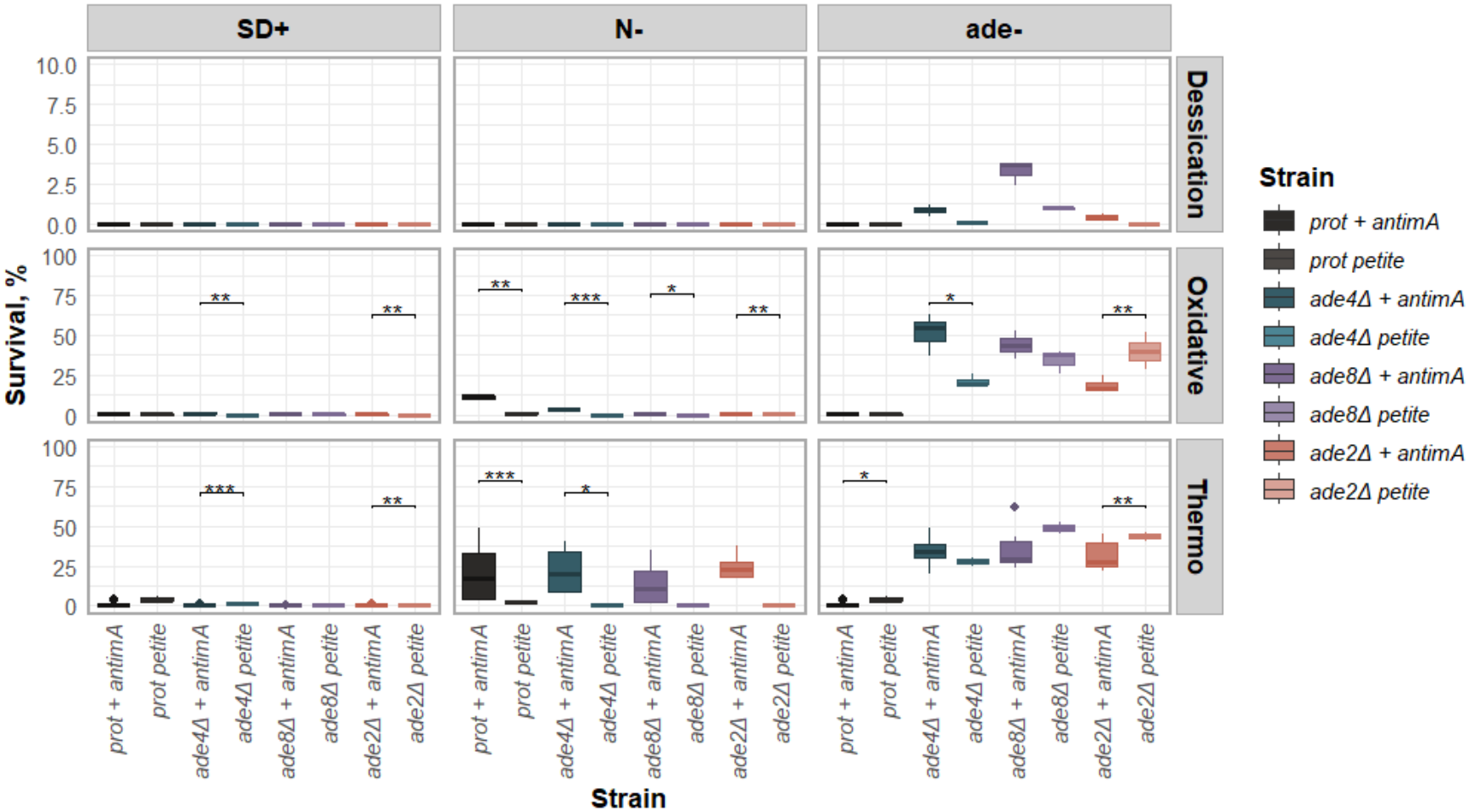
Acute stress tolerance of adenine auxotrophic yeast strains and their respective petite mutants. Viability after oxidative stress (10mM H_2_O_2_ for 20 minutes), thermal stress (50°C for 7 min) and desiccation; the boxplots represent the median and interquartile range of at least three biological and at least eight technical replicates. Asterisks denote statistically significant differences between the antimycin A-treated (50 µM) strain and its petite derivative strain (Welch’s t-test, * p<0.05, ** p<0.01, ***p<0.001).

**Figure 6.**
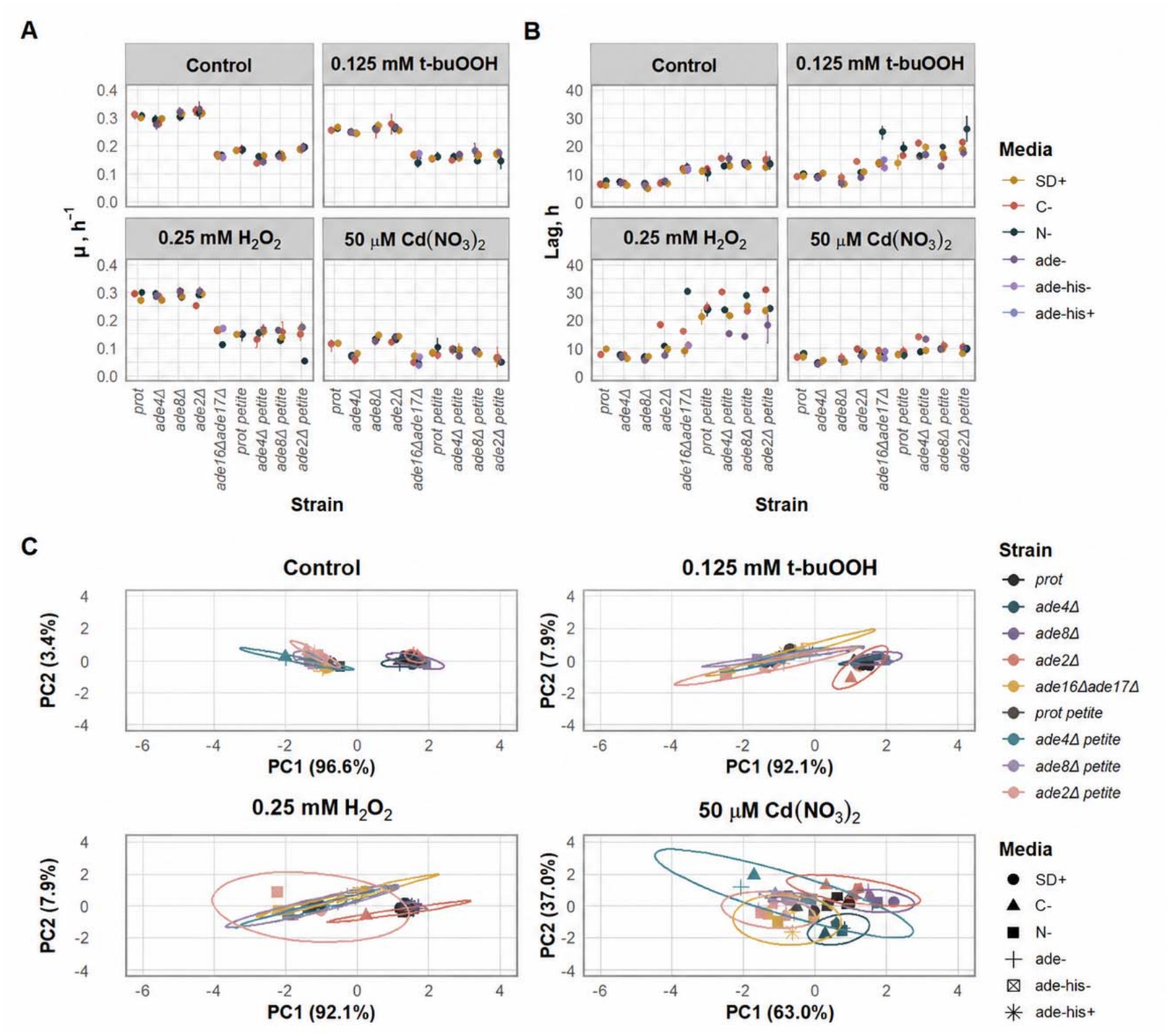
Chronic stress tolerance of adenine auxotrophic yeast strains and their respective petite mutants. A) maximum specific growth rate (μ) and B) lag phase length. Points denote the mean values, and error bars the standard deviations of at least four biological replicates. The colour denotes the pre-cultivation media. C) PCA of mean μ and lag values. Ellipses show the 95% confidence interval for each strain.

Following cultivation in SD+, survival was very low under all three stress conditions, despite statistically significant differences between some of the parental-petite pairs. After nitrogen starvation, oxidative-stress survival was significantly higher in antimycin A-treated cells than in their petite derivatives for all four genotype pairs. A similar pattern was observed after thermal stress, although differences were statistically significant only for the prototroph and *ade4*Δ. Neither antimycin A-treated nor petite cells showed appreciable desiccation survival following nitrogen starvation. Purine starvation, however, produced a different pattern. Both antimycin A-treated parental cells and petite derivatives of *ade4*Δ, *ade8*Δ and *ade2*Δ showed substantial oxidative and thermal stress resistance, whereas desiccation survival remained comparatively low (Figure 5). Oxidative stress survival was significantly higher in antimycin A-treated *ade4*Δ than in its petite derivative, whereas the opposite was observed in *ade2*Δ. The *ade2*Δ petite strain also showed significantly higher thermal stress survival than its antimycin A-treated counterpart, while no significant differences were detected for *ade4*Δ and *ade8*Δ under this stress condition. Thus, unlike nitrogen starvation, purine starvation was associated with substantial oxidative and thermal stress resistance even in the absence of respiratory competence.

We next examined whether the differences in acute stress survival were also reflected in growth during prolonged exposure to oxidative and metal-induced stress (Figure 6A, B). In the absence of added stressors, the prototrophic strain and the *ade4*Δ, *ade8*Δ and *ade2*Δ mutants grew at similar rates (approximately 0.28–0.33 h⁻¹) and resumed growth after relatively short lag phases. Their petite derivatives grew approximately twice as slowly and generally required longer to resume growth. The *ade16*Δ*ade17*Δ mutant already exhibited a petite-like growth phenotype under control conditions, with a growth rate of approximately 0.16-0.17 h⁻¹ and a lag phase of 11-13 h.

The differences between parental and petite strains persisted during peroxide exposure. In the presence of 0.125 mM tert-butyl hydroperoxide, parental strains maintained higher growth rates and generally shorter lag phases than their petite derivatives, while *ade16*Δ*ade17*Δ remained close to the petite strains. Nutrient preconditioning had a more pronounced effect with 0.25 mM H₂O₂. Although their growth rates remained low, the *ade4*Δ, *ade8*Δ and *ade2*Δ petite derivatives resumed growth sooner after purine starvation than after carbon or nitrogen starvation, the latter two conditions often producing lag phases exceeding 20 h. A similar response was observed in *ade16*Δ*ade17*Δ, where the lag phase decreased from nearly 30 h following nitrogen starvation to approximately 10–12 h following purine starvation, approaching the lag durations of respiration-competent mutants. In contrast to peroxide exposure, cadmium (50 µM Cd(NO₃)₂) strongly reduced growth rates in nearly all strains, while lag phases generally remained between 5 and 14 h, with considerable overlap between parental and petite strains (Figure 6A, B).

These patterns were also reflected in the principal component analysis of growth rate and lag duration (Figure 6C). In control cultures and under both peroxide treatments, parental strains and their petite derivatives occupied largely separate regions of the phenotypic space, with *ade16*Δ*ade17*Δ generally falling within or close to the petite-associated region. Under H₂O₂ exposure, the distribution also reflected the shorter lag phases of purine-starved respiration-deficient strains, whereas under cadmium exposure, considerable overlap between parental and petite strains was observed. Pairwise statistical comparisons of strain phenotypes are provided in Supplementary Table S4. Overall, although purine starvation did not overcome the growth-rate limitations associated with respiratory deficiency, it was associated with increased acute oxidative and thermal stress survival and facilitated subsequent growth recovery under H₂O₂ exposure.

## Discussion

Starvation for metabolites required by auxotrophic cells does not always resemble natural starvation, such as nitrogen or carbon deprivation. In budding yeast, depletion of an auxotrophic requirement usually causes glucose wasting, delayed cell-cycle arrest and poor survival [16, 35]. Purine starvation is an interesting exception, as it induces a quiescence-like state characterised by cell-cycle arrest, trehalose accumulation and increased stress resistance [12, 36]. In the present study, we found that part of this acquired stress resistance was retained even when mitochondrial respiration was severely impaired. However, the protective effects depended on the preceding nutrient conditions and the nature of the subsequent challenge and did not necessarily translate into improved growth recovery.

### Respiratory deficiency, retrograde signalling and starvation-induced stress adaptation

The question of how oxygen consumption capacity and the influence of mitochondrial metabolism contribute to the determination of the stress tolerance phenotype has been a topic of interest in yeast research for some time. Studies draw various conclusions - depending on the experimental conditions, petite strains can be more resistant, equally resistant, or more sensitive to stress conditions than their respiratory-competent parents. In our experiments, nitrogen-starved parental strains treated with antimycin A retained considerably higher oxidative and thermal stress resistance than their corresponding petite derivatives, whereas both groups showed very limited desiccation tolerance (Figure 5). Purine starvation produced a different response: the *ade4*Δ, *ade8*Δ and *ade2*Δ petite strains retained substantial oxidative and thermal stress resistance, in some cases approaching or exceeding the survival of antimycin A-treated cells. These findings indicate that respiratory competence is not strictly required for retaining protection acquired during purine starvation. This agrees with Petti et al. [16], who found that survival during prolonged starvation correlated more strongly with oxidative-stress defence and non-respiratory mitochondrial functions than with respiration itself.

Although antimycin A treatment and the petite state both impair respiration, their physiological consequences are not identical. Antimycin A inhibits electron transfer through respiratory-chain complex III, while the mitochondrial genome and other components of the respiratory machinery remain present. In contrast, petite strains have stable respiratory defects associated with mitochondrial DNA loss or alteration, accompanied by broader metabolic changes [37]. These two conditions may also differ in ROS production: antimycin A treatment has been shown to increase intracellular superoxide and H₂O₂ levels, whereas mitochondrial DNA-deficient petite strains can exhibit lower ROS levels [38]. Epstein et al. [17] also demonstrated that antimycin A-treated and petite cells activate partly overlapping, but not identical, transcriptional responses. These differences may help explain why the two groups in our study did not show equivalent stress-survival phenotypes. Slow growth itself may also contribute to thermal stress resistance, as previously demonstrated in both respiratory-competent and respiration-deficient yeast [39]. However, this alone is unlikely to explain the marked differences in stress resistance of petite strains following nitrogen and purine starvation.

One possible mechanism supporting stress resistance in respiration-deficient cells is mitochondrial retrograde (RTG) signalling. This pathway responds to mitochondrial dysfunction and is influenced by nutrient availability and TOR signalling, promoting changes in mitochondrial and peroxisomal metabolism that compensate for impaired mitochondrial functions [40, 41]. RTG signalling contributes to the growth of petite yeast [37], while disruption of RTG1 or RTG2 reduces the ability of yeast cells to decompose externally supplied H₂O₂ and maintain viability during oxidative stress [42]. However, RTG signalling alone may not explain the differences observed between nitrogen and purine starvation, and additional protective mechanisms induced specifically during purine starvation may be involved. Our previous work showed that purine-starved cells exhibit changes in trehalose metabolism, relatively preserved expression of genes associated with the pentose phosphate pathway and increased expression of genes encoding stress-protective proteins, including Ctt1p and Hsp12p [12, 36]. These responses could support cellular protection despite impaired respiration, with the pentose phosphate pathway contributing to NADPH-dependent antioxidant defence. The possibility that starvation-induced protective responses can compensate for the absence of respiratory activity is also supported by Kronig et al. [22], who demonstrated that activation of the Msn2/4-dependent environmental stress response can preserve survival in quiescent respiration-deficient cells. Although RTG activity and the contribution of individual protective pathways were not directly examined here, their combined effects may contribute to the stress resistance observed in purine-starved petite strains.

### The distinct mitochondrial phenotype of *ade16*Δ*ade17*Δ

Among the adenine-biosynthesis mutants examined, *ade16*Δ*ade17*Δ showed the most distinct physiological phenotype, characterised by undetectable oxygen consumption, slow growth and prolonged lag phases, even in complete medium supplemented with adenine and histidine (Figures 4 and 6). The double deletion removes two bifunctional isozymes, Ade16p and Ade17p, which catalyse the final reactions of *de novo* IMP synthesis, and also results in histidine auxotrophy [43, 44]. Disruption of these reactions is known to cause accumulation of AICAR (ZMP), an intermediate with broad regulatory effects on purine and histidine metabolism [45]. High intracellular AICAR concentrations have also been associated with disturbed nucleotide homeostasis, growth inhibition and prolonged lag phases in budding yeast [46]. Although intracellular AICAR was not measured in this study, its accumulation may partly explain the unusual growth characteristics of *ade16*Δ*ade17*Δ.

A particularly interesting observation was that the respiratory defect of *ade16*Δ*ade17*Δ persisted despite distinct transcriptional responses to nitrogen and purine starvation. Following nitrogen starvation, the mutant showed broad downregulation of genes associated with mitochondrial processes, whereas the other mutants generally showed enrichment of upregulated respiration-associated genes (Figure 3). Purine starvation produced a different response, with upregulation of genes associated with several ATP- and TCA-cycle-related processes, alongside downregulation of genes associated with mitochondrial gene expression and translation. Despite these differences, oxygen consumption remained undetectable under both starvation conditions (Figure 4), suggesting that the transcriptional response alone was insufficient to restore measurable respiratory activity.

AICAR accumulation and disturbances in nucleotide metabolism may therefore affect not only growth but also mitochondrial function. Although Ade16p and Ade17p are cytosolic enzymes, purine and folate metabolism are closely connected with mitochondrial biosynthetic processes, including the supply of one-carbon units for de novo purine synthesis [4]. Studies in mammalian cells have associated AICA riboside treatment and intracellular ZMP accumulation with impaired mitochondrial oxidative phosphorylation and respiratory capacity [47, 48, 49]. However, the mechanisms may differ in yeast, which lacks mammalian-type respiratory-chain complex I. A stable mitochondrial defect could also contribute to the phenotype of *ade16*Δ*ade17*Δ, either independently of or in association with AICAR accumulation. In our experiments, *ade16*Δ*ade17*Δ resembled the petite strains in growth rate and lag duration (Figure 6), although this similarity does not necessarily indicate the same underlying defect. However, Vowinckel et al. [37] demonstrated that slow growth in petite yeast is associated not only with respiratory deficiency but also with impaired mitochondrial iron metabolism and TCA-cycle activity. Similar disturbances in mitochondrial biosynthetic functions could contribute to the petite-like phenotype of *ade16*Δ*ade17*Δ, although further experiments would be needed to distinguish these possibilities.

### Stress-specific effects of nutrient history and mitochondrial dysfunction

The differences in stress resistance and growth recovery may partly reflect the distinct cellular effects of the tested stressors. Although H₂O₂, tert-butyl hydroperoxide (t-BuOOH) and cadmium can all cause oxidative damage, their cellular targets and defence mechanisms are not identical. H₂O₂ can be decomposed by catalases and peroxiredoxins [50, 51], whereas t-BuOOH can cause damage to membrane lipids and protein thiols, and its detoxification depends strongly on thioredoxin-dependent peroxiredoxins [51]. Cadmium toxicity, in contrast, involves interactions with protein thiol groups, disturbed metal homeostasis and indirect oxidative stress, with defence mechanisms involving glutathione metabolism and vacuolar sequestration [52, 53].

These differences may partly explain why the effects of purine starvation were more pronounced during H₂O₂ exposure than during growth in the presence of t-BuOOH or cadmium (Figure 6). The relatively favourable response to H₂O₂ may be associated with antioxidant systems that remain functional in respiration-deficient cells. Collinson and Dawes [54] demonstrated that petite yeast can acquire resistance to H₂O₂, while cytosolic catalases and peroxiredoxins can contribute to peroxide removal. However, our growth experiments cannot distinguish improved H₂O₂ decomposition, faster recovery after oxidative damage or differences in the proportion of cells able to resume growth. In contrast to oxidative and thermal stress, purine starvation provided relatively little protection against desiccation in petite strains (Figure 5). This observation is consistent with the findings of Calahan et al. [14], who showed that respiratory activity during preceding growth contributes to the establishment of desiccation tolerance. Thus, the protective mechanisms induced during purine starvation appear to be more effective against certain stresses than others.

The selective protection observed under stress conditions raises the question of whether purine starvation also prepares cells to adapt to subsequent changes in nutrient availability. Our carbon-source experiments did not reveal a consistent advantage of purine starvation during the transition to galactose (Figure 1; Supplementary Figure S2). Instead, carbon starvation shortened the subsequent lag phase in both glucose and galactose, with a particularly pronounced effect on the galactose-to-glucose lag ratio in *ade16*Δ*ade17*Δ. This observation is interesting in the context of the carbon-source-dependent effects of AICAR accumulation reported by Ceschin et al. [46]. Together with the previously observed higher glycerol production rates in *ade16*Δ*ade17*Δ [12], it further suggests that this mutant has altered carbon metabolism and is particularly sensitive to its preceding cultivation conditions. More generally, the importance of nutrient history for subsequent carbon-source adaptation has also been demonstrated by Bagamery et al. [55].

A similar lack of general protection was observed in the experiments with metabolic inhibitors (Figure 2). Although purine starvation was associated with less pronounced growth inhibition under particular conditions, notably in methotrexate-treated *ade4*Δ, it did not provide a consistent growth advantage. Thus, the physiological state established during purine starvation does not appear to confer broad tolerance to subsequent disturbances in cellular metabolism.

Taken together, these results suggest that the effects of purine starvation on subsequent cellular adaptation are selective. The acute stress assays demonstrate increased survival after particular challenges, while the chronic stress experiments show that cells can sometimes resume growth sooner without an accompanying increase in growth rate. These history-dependent responses can be considered a form of metabolic memory, the consequences of which depend on both respiratory competence and the nature of the subsequent challenge. Thus, improved stress survival and subsequent growth recovery should be considered as related but distinct outcomes of starvation-induced adaptation.

### A broader perspective on the link between mitochondrial and purine metabolism

Our findings extend our understanding of how disruptions in *de novo* purine biosynthesis have consequences beyond nucleotide deficiency, affecting mitochondrial function and the ability of cells to adapt to changing environmental conditions. The distinct phenotype of ade16Δade17Δ may also be relevant to the study of human disorders associated with AICAR accumulation, particularly AICA-ribosiduria, caused by deficiency of ATIC, the human counterpart of Ade16p and Ade17p [56, 57]. Human ATIC-deficient cells accumulate ZMP and exhibit extensive transcriptional changes [58]. Although respiratory deficiency has not been established as a characteristic of this disorder, our results suggest that mitochondrial metabolism may be another relevant aspect to investigate in models of ATIC deficiency.

Several experiments could help clarify the mechanisms underlying these observations and their physiological consequences. Measurements of intracellular AICAR and nucleotide pools, together with further characterisation of mitochondrial function, could help determine the origin of the distinct phenotype of *ade16*Δ*ade17*Δ. The contribution of retrograde signalling to stress resistance could be examined using *rtg1*Δ or *rtg2*Δ mutants, alongside analysis of antioxidant defence mechanisms. Beyond these mechanistic questions, competition assays following nutrient preconditioning could help distinguish the contributions of lag duration and growth rate to relative fitness under challenging conditions. Growth assays on different fermentable and non-fermentable carbon sources could further characterise the metabolic flexibility of adenine auxotrophs. These approaches would help establish whether the effects of purine starvation extend beyond stress survival and faster growth recovery to improved fitness under changing environmental conditions.

