## Supplementary figures and images for "Metabolic memory and mitochondrial function shape stress adaptation in budding yeast adenine auxotrophs"

### Supplementary Figure S1

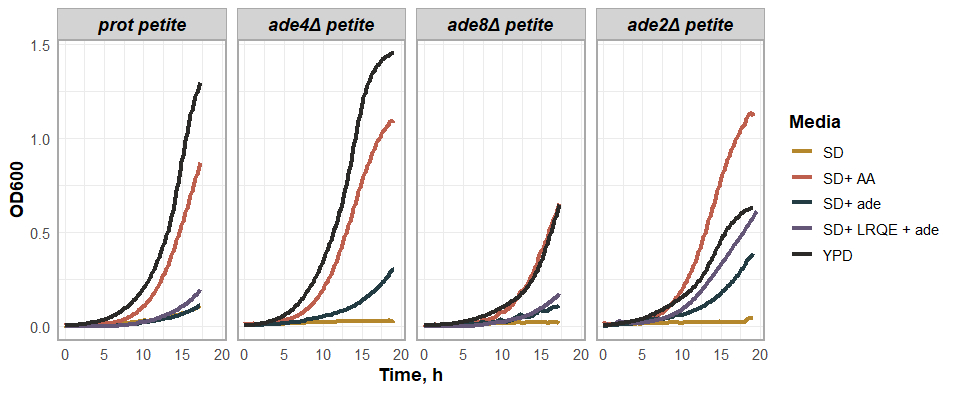

### Supplementary Figure S2

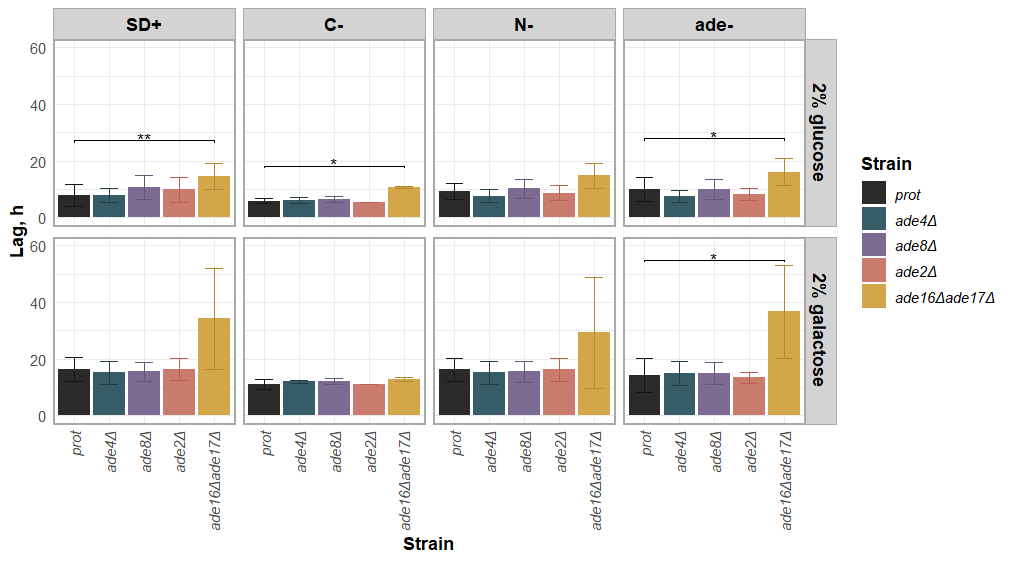

### Supplementary Figure S3

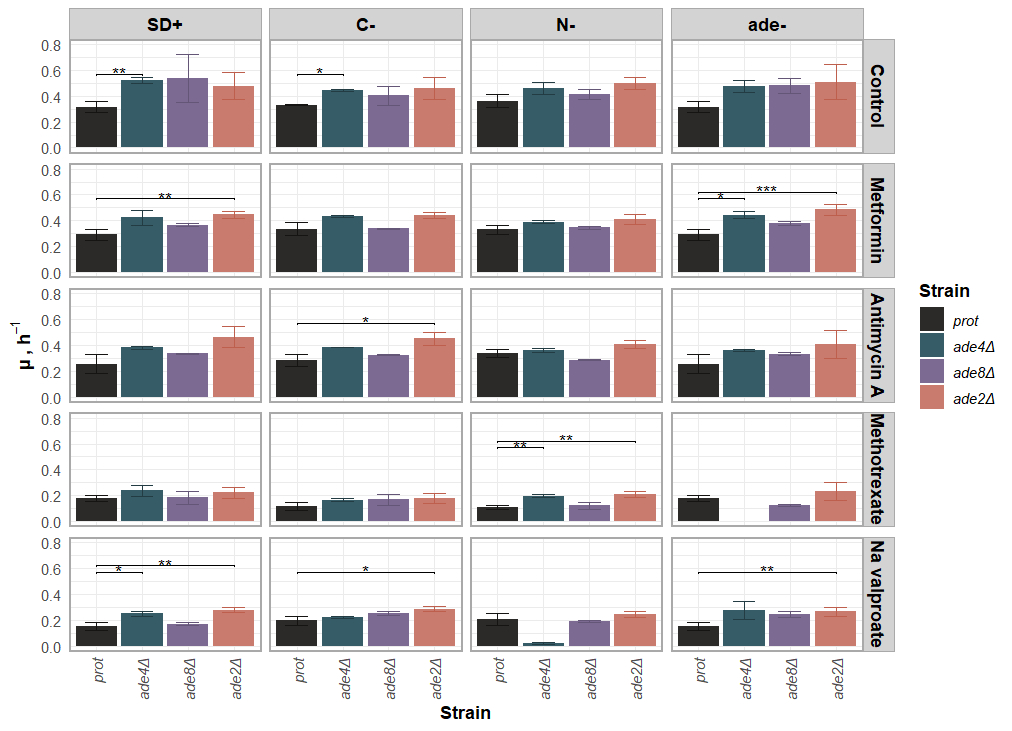
